# How well does a single AlphaFold structure predict HDX-MS? A benchmark of 1,454 public datasets using CaudipteryX

**DOI:** 10.64898/2026.12.17.774569

**Authors:** Rupam Bhattacharjee, Glenn R Masson

## Abstract

Hydrogen–deuterium exchange mass spectrometry (HDX-MS) is widely used to study protein dynamics and interactions. Interpreting HDX data structurally usually requires a protein model that maps solvent uptake in three-dimensional space. Recent methods fit ensembles of structures to HDX data, but most experimentalists work with a single experimental or AlphaFold structure, and few forward models have been tested at scale against peptide-level data on single structures. Here we present CaudipteryX, an open-source program that predicts peptide-level deuterium uptake from a single structure. It uses the Best and Vendruscolo (BV) protection-factor model with intrinsic exchange rates corrected for pH, temperature and D_2_O content. We curated a benchmark databank from public HDX-MS deposits: 536,851 measurements from 147 studies of 261 proteins producing 1,454 datasets, with labelling conditions, time units and back-exchange handling checked against each study’s own files. Predictions from AlphaFold structures using the BV model agreed with measured uptake with a pooled Pearson r of 0.59 (RMSE 0.28, the median dataset had r = 0.68 and the median study r = 0.67). X-ray structures performed no better. Using 2,343 partially misfolded decoys of 237 proteins, we found HDX-MS readily identified unfolded segments and misplaced structural elements (correct structure preferred in 90% and 84% of cases) but detected register shifts in only about 65% of cases. Normalising each peptide to a fully deuterated control improved agreement in each study where this was possible. Inclusion of fitted per-peptide loss factors, electrostatic terms and alternative reference rates were systematically tested and each failed to significantly improve the fit. CaudipteryX and the benchmark databank provide a baseline for structure-based interpretation of HDX-MS and a test set for ensemble methods.

## Introduction

Hydrogen Deuterium Exchange Mass Spectrometry (HDX-MS) rapidly measures the rate at which a protein backbone amide hydrogens exchange with the deuterium surrounding the solvent. The rate of solvent exchange is slowed by hydrogen bonding (typically arising from secondary structure elements such as alpha helices and beta sheets) and solvent exclusion through burying of protein elements in a globular core (Masson *et al*, 2019; Vinciauskaite & Masson, 2023). In the last 10 years, there has been a notable increase in HDX-MS studies; HDX-MS is now routinely used for the mapping of protein binding sites, allostery and the effects of mutations, with thousands of datasets being deposited in the PRIDE/ProteomeXchange databases (Perez-Riverol *et al*, 2024; Deutsch *et al*, 2022). This has created a resource of “real world” HDX-MS data which can be used to test structural models at scale.

To test the veracity of structural models using HDX-MS data requires a ‘forward model’; a calculation that turns that structural model into predicted solvent exchange uptake. The most widely used empirical model is the “Best and Vendruscolo” model (BV model) (Best & Vendruscolo, 2006; Vendruscolo *et al*, 2003) which estimates each amide’s protection factor from its number of heavy atom contacts and hydrogen bonds. By combining the BV model with the intrinsic exchange rates for unstructured peptides (Bai *et al*, 1993; Connelly *et al*, 1993), we can predict the deuteration level of peptides (under certain constraints) at each labelling time. More mechanistic models attempt similar results by identifying exchange competent conformation from simulations (Bradshaw *et al*, 2020; Lee *et al*, 2021; Martens *et al*, 2019; Walters *et al*, 2025; Jia *et al*, 2023; Kihn *et al*, 2024), however how readily applicable and how broadly these simulations benefit HDX prediction is unclear.

Three recent preprints address this using an ensemble approach. ValDX (Siddiqui *et al*, 2026) provides a validation framework for fitting structural ensembles to HDX-MS and shows that a good fit to uptake curves does not itself identify the correct ensemble. Byju et al (Byju *et al*, 2026) reweights ensembles for several states while simultaneously fitting a shared per-peptide deuterium loss correction, so the data without a robust fully deuterated control can be used. Streit et al. (Streit *et al*, 2026) benchmark forward models against HX-NMR determined protection factors for 65 protein and introduce a model with electrostatic terms. These studies examine tens of systems in depth, mostly using a molecular dynamic ensemble.

Many HDX-MS users however do not routinely engage in molecular dynamics, and do not have an ensemble of structures, and may be working with a single structure either derived empirically using Cryo-EM/X-ray crystallography or, increasingly, AlphaFold3 (Abramson *et al*, 2024; Jumper *et al*, 2021; Varadi *et al*, 2021). For these users of HDX-MS, there is perhaps a simpler question: how much of the measured uptake can a single structure explain, and can the HDX-MS data tell a “correct” structure from those whose predicted structures diverge? Or, perhaps more succinctly, is the (predicted) structure I am using to interpret my HDX-MS data broadly in agreement with that data?

Here we present CaudipteryX, a program that predicts peptide-level HDX-MS uptake from a single structure and scores it against bottom-up (*i*.*e*. peptide level) HDX-MS data, using a BV based model. To test the ability of the BV model to accurately predict single-structure prediction, we assembled a curated benchmark database, consisting of 1,454 datasets from 147 deposited studies, with experimental conditions checked for each study. We used this database to measure the accuracy of single-structure prediction, to compare AlphaFold predicted solvent exchange to that of empirically derived structures, and to test whether HDX-MS can discriminate native structures from 2,343 partially misfolded decoy structures.

We also tested, at scale, three refinements proposed in recent studies; *i*) per-peptide loss factors, *ii*) additional electrostatic terms for the BV model, and *iii*) alternative intrinsic-rate references. By testing these parameters against “real world” data, we saw little benefit from these adjustments, due largely to the imprecise nature of back-exchange adjustment to HDX-MS datasets.

## Results

### CaudipteryX predicts peptide uptake from a single structure

CaudipteryX is a python based open source piece of software that takes a single structure (PDB or mmCIF, experimental or AlphaFold), the labelling conditions and, optionally, an experimental uptake table, and returns predicted uptake for every peptide and timepoint (Figure 1). The protection factor for each residue, *i*, is the ratio (P_i_^exp^ = k_i_^int^/k_i_^ex^), of the intrinsic rate (k_i_^int^) observed in an unstructured peptide to the observed amide hydrogen exchange rate (k_i_^ex^)(Hvidt & Nielsen, 1966). For each backbone amide it counts heavy atom-contacts within 6.5 Å of the nitrogen and hydrogen, and computes the predicted protection factor using the Best-Vendruscolo formula (Best & Vendruscolo, 2006):

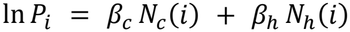

Where *N*_*c*_ (*i*) is the number of heavy atoms in the protein with 6.5 Å of the amide N of residue *i*, and *N*_*h*_(*i*) is the number of hydrogen bonds formed by the amide H of residue *i* – typically set to a cutoff of 2.4 Å between the donor hydrogen and acceptor, with standard constants of 0.35 for *β*_*c*_ and 2.0 for *β*_*h*_. The intrinsic rates are calculated from the protein amino acid sequence, the pD, temperature and D_2_O fraction, and the peptide uptake is the sum of residue-level deuteration, excluding prolines and the first residue of each peptide.

**Figure 1:**
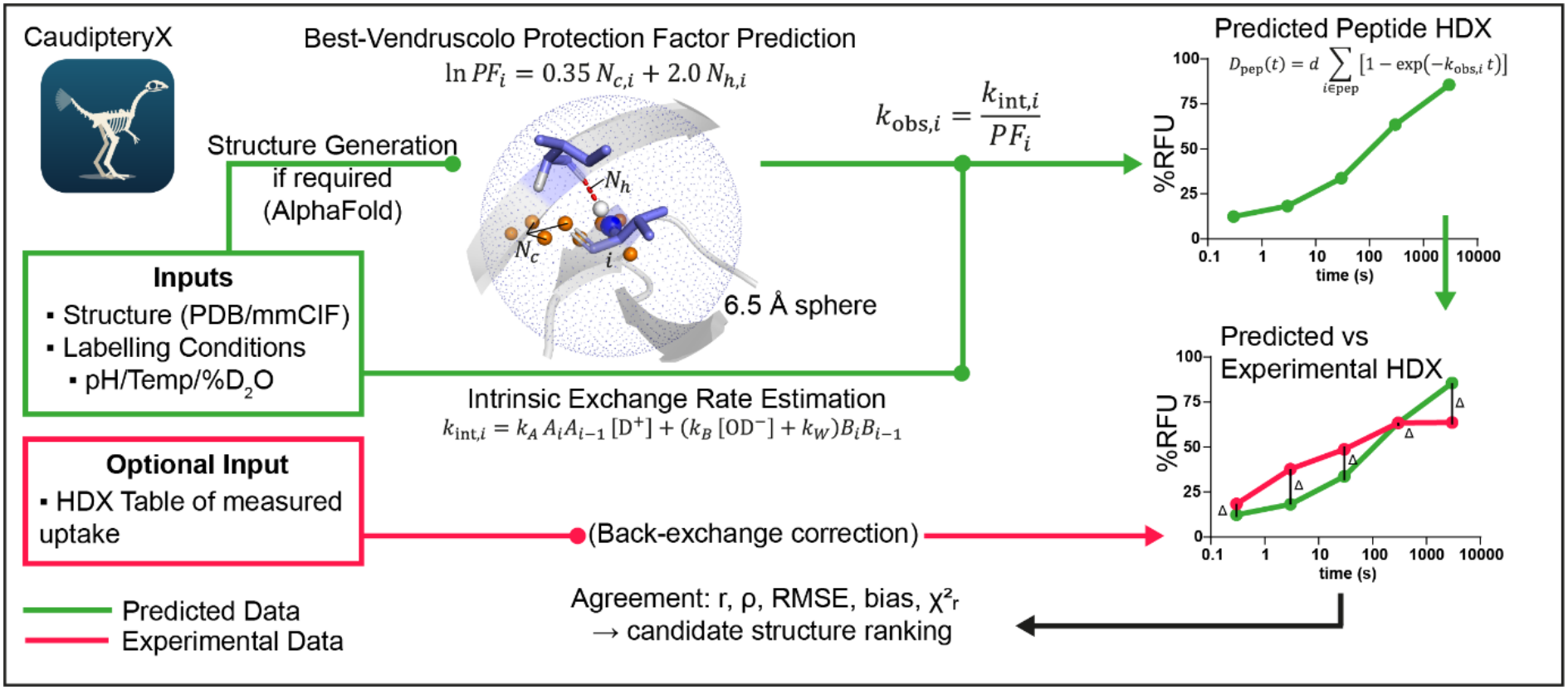
The CaudipteryX workflow. From an input structure (PDB or mmCIF; an AlphaFold model if no structure is available) and the labelling conditions (pH, temperature, D_2_O fraction), CaudipteryX counts, for the backbone amide of each residue i, the heavy atoms within 6.5 Å of the amide nitrogen (Nc, orange spheres; residues i−2 to i+2 excluded) and the hydrogen bonds made by the amide hydrogen (Nh, red dashes), and converts them to a protection factor with the Best–Vendruscolo model, ln PFi = 0.35·Nc,i + 2.0·Nh,i. Intrinsic exchange rates kint,i are estimated from the sequence, pD and temperature (poly-DL-Ala reference), and observed rates are kobs,i = kint,i / PFi. Predicted peptide uptake (green) is Dpep(t) = d·Σ[1 − exp(−kobs,i·t)], summed over the peptide’s amides excluding prolines and the first residue, where d is the D_2_O fraction, and is shown as relative fractional uptake (%RFU, the percentage of exchangeable amides deuterated). When a table of measured uptake is supplied (red), it is corrected for back-exchange and compared with the prediction at every labelling time; the residuals (Δ) give Pearson r, Spearman ρ, RMSE, mean bias and reduced χ^2^, by which candidate structures are ranked. The structure shown is the AlphaFold model of NEDD8 (UniProt Q15843), amide of Val5; uptake curves are illustrative.

When experimental data are supplied, the program reports per-peptide and per-dataset agreement and can rank several candidate structures against the same data.

CaudipteryX then compares prediction and measurement in a peptide-by-peptide manner, at each labelling time on the scale of fractional uptake (*i*.*e*. deuterons per exchangeable amide), in order not to bias for peptide length where longer peptides would appear statistically superiors to smaller peptides. CaudipteryX reports RMSE for fractional uptake, mean bias (predicted-measured), Pearson r, and Spearman ρ (rank order of peptides by uptake).

### A curated benchmark of 1,454 HDX-MS datasets

To test the accuracy of the BV model across real world HDX-MS data, we created a curated databank of peptide-level Relative Fractional Uptake (RFU) data. By systematic searching of the PRIDE and associated ProteomeXchange data repositories, we assembled 1,454 usable datasets (a dataset being defined as one protein state in one study) from 147 deposited studies (Figure 2, Table S1, S2, S3), from 261 proteins with 28,637 unique peptides, contributing to 536,851 datapoints (peptide x state x time). For each study we made use of reported supplementary data, especially the “Table 1” as suggested in the community agreed HDX-MS guidelines (Masson *et al*, 2019), and labelled datasets by the pD, temperature and fraction of D_2_O present in the dataset, and noted if any Maximally Deuterated protein controls had been attempted, alongside any corrections or measurements for back-exchange.

**Figure 2:**
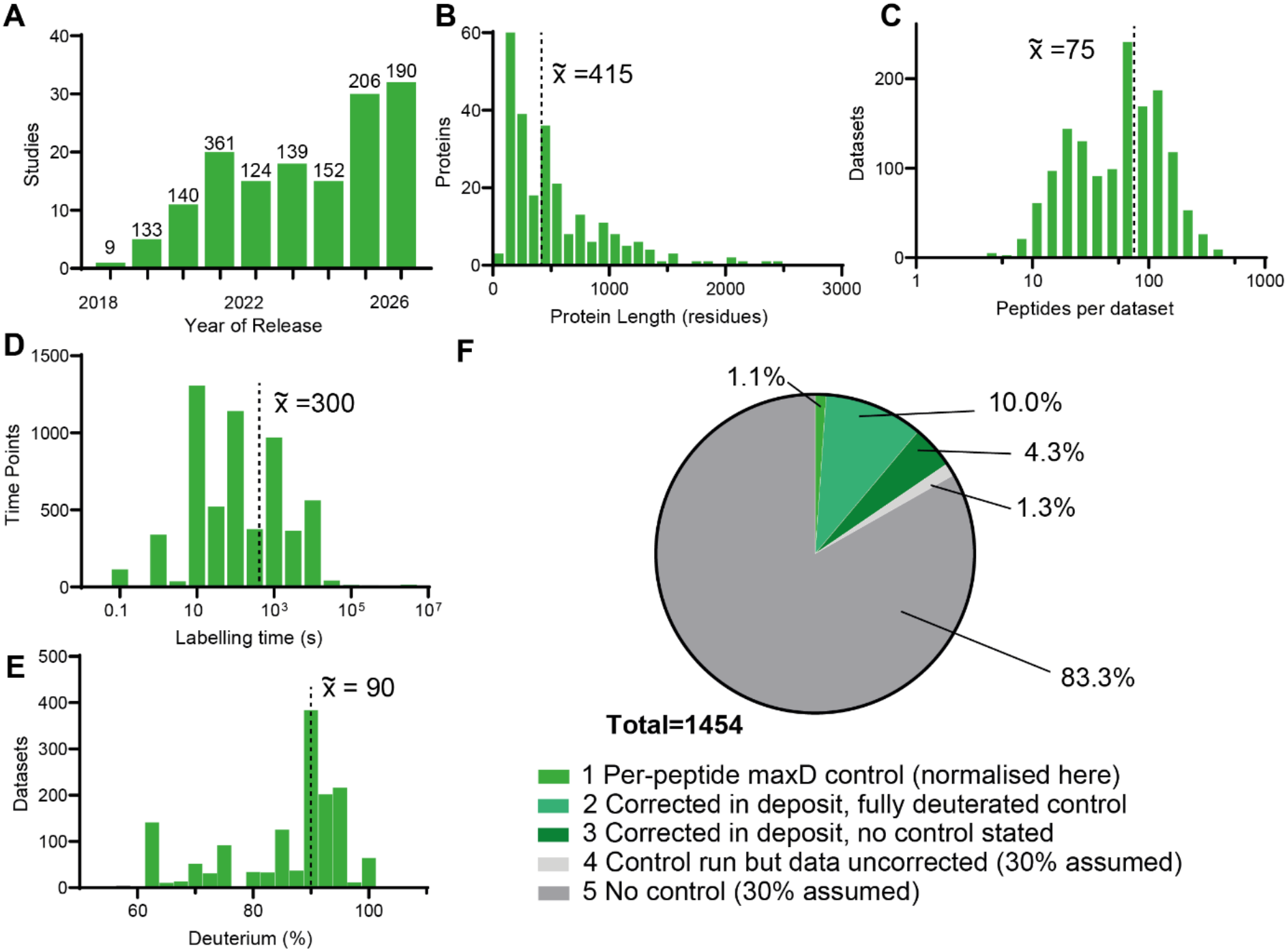
Database Characteristics. (**A**) Dataset by year of release (**B**) Protein length per protein (249 proteins). In each graph the median value is shown as a dashed line (**C**) Number of peptides per dataset (**D**) Distribution of timepoints across all datasets (**E**) Reported amount of deuterium in each dataset (**F**) Distribution of datasets by their back-exchange treatment.

**Table 1.** Benchmark datasets by back-exchange handling.

| Normalisation | Studies | Datasets | Median r | Median RMSE | Median bias |
|---|---|---|---|---|---|
| Per-peptide maxD control | 2 | 16 | 0.856 | 0.177 | -0.117 |
| Corrected in deposit, fully deuterated control | 15 | 146 | 0.757 | 0.257 | +0.141 |
| Corrected in deposit, no control stated | 7 | 63 | 0.699 | 0.262 | +0.135 |
| Control run but data uncorrected (30% assumed) | 2 | 19 | 0.627 | 0.310 | -0.172 |
| No control (30% assumed) | 121 | 1210 | 0.676 | 0.257 | +0.053 |

The median dataset has 75 peptides at 4 labelling times, and the median peptide length is 12 residues long. Labelling conditions span from pH 5.6-9.0 (median 7.5), 0-32 °C (median 22 °C) and 90% D_2_O with labelling times from 60 ms to 50 h (the longest labelling time was 62.5 days). The largest study contributes 6% of all measurements, and the largest five combined contribute 17.5%. Of note was that back-exchange handling varied widely. Only 24 of 147 (16%) studies reported data corrected for back-exchange or normalisation to a fully deuterated control, and so the remaining 84% of studies we assumed a uniform 30% loss. This aligns with the work of Byju et al who found that 76% of studies lacked a back-exchange loss correction (Byju *et al*, 2026). Applying a flat 30% back-exchange correction resulted in 15,880 of the 536,851 (2.96%) of the datapoints to have a measured %D2O of >100 (10,006 of which were less than 110%). However, datasets with the own measured back exchange correction also showed several peptides with >100% D_2_O (365 datapoints).

There was also inconsistency in whether the reported data had been corrected for deuterium levels (*i*.*e*. whether a back-calculation had been applied to make the maximum level of deuterium (100% deuteration) equal to the fraction of deuterium in the labelling buffer (frequently around 0.9, but often less). Studies were checked post-hoc to see if any % deuterium values were >100%, which would be suggestive of a double correction. In the case of labelling being conducted at “room temperature” 22 °C was used as a standard.

### A single AlphaFold Structure explains a substantial part of the measured uptake

To determine the relative accuracy of the BV to predict HDX rates from AlphaFold data, we generated structures (AlphaFold database models were used for 129 studies, ESMFold for 6 studies using folds not available on the AlphaFold database) of each reported study using the Uniprot accession data. To conduct BV analysis, hydrogen atoms were generated for backbone amides (as AlphaFold structures lack hydrogen atoms). A baseline analysis used the standard BV values, using the intrinsic exchange rates determined via the poly-DL-alanine reference (Nguyen *et al*, 2018). Across the 536,851 peptide measurement events, predictions from AlphaFold structures correlated with a measured deuterium uptake with a pooled Pearson r of 0.592 (Spearman 0.613; RMSE 0.276 fractional uptake; mean bias +0.047 (Figure 3)), and 58% of predictions fell with 0.2 of the measurement (Table 2). Summarised per dataset and per study, agreement was higher – the median dataset had a r = 0.682 (with an interquartile range of 0.581-0.749) and the median study r – 0.673 (0.581-0.740), so the result was not overly biased by a few of the larger studies (see Table S4).

**Figure 3.**
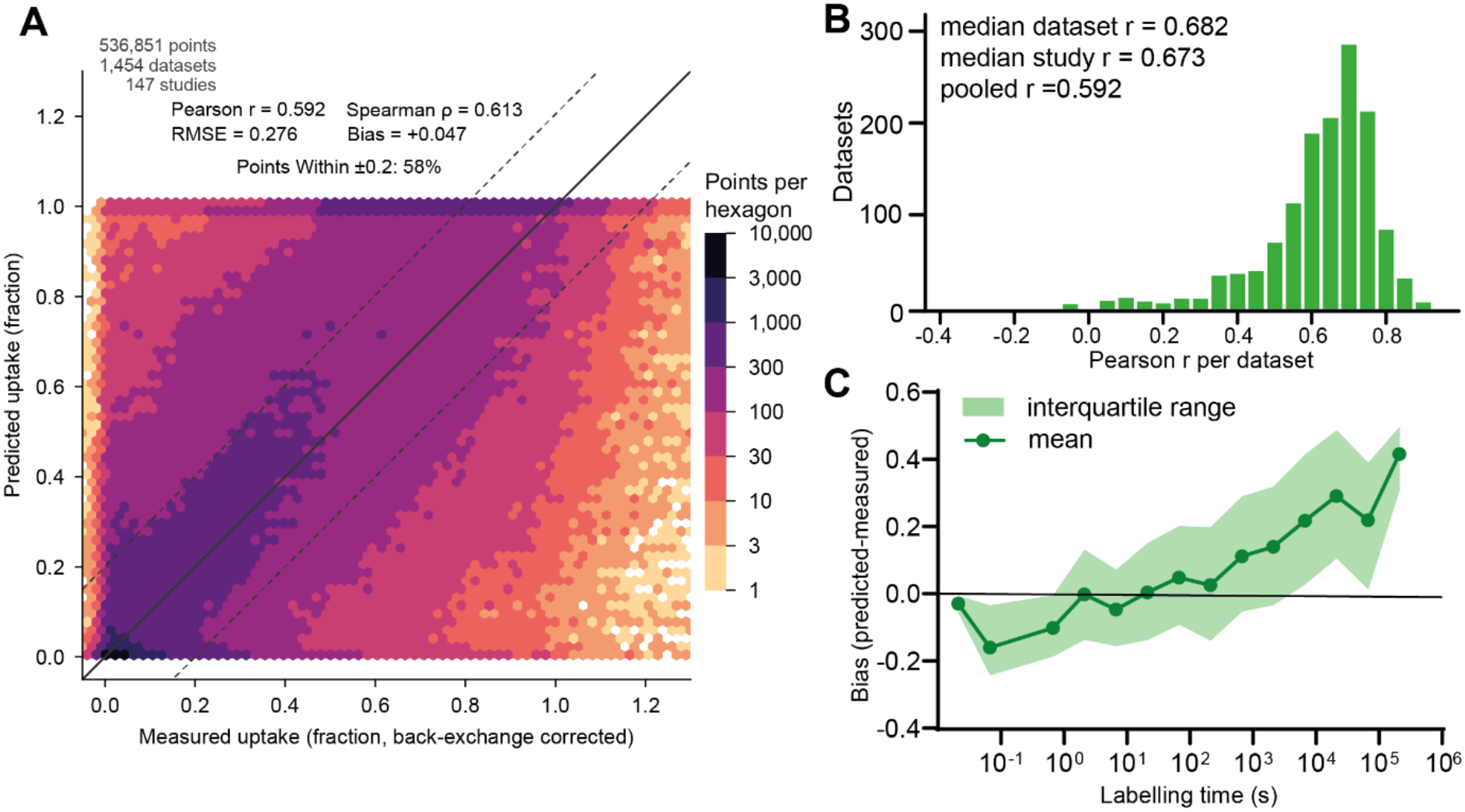
Agreement of predicted with measured uptake across the benchmark. (**A**) Predicted versus measured fractional uptake for all 536,851 measurements (1,454 datasets, 147 studies), with predictions from AlphaFold models; measured uptake is corrected for back-exchange as described in Methods. Colour gives the number of points per hexagon. The solid line is y = x and dashed lines mark ±0.2; 869 points with measured uptake above 1.3 and 98 below −0.05 lie outside the plotted range but are included in the statistics. Stats were conducted on non-pooled data (**B**) Distribution of Pearson r per dataset (dashed line: median 0.682; dotted line: pooled r 0.592); the median of per-study medians is 0.673. (**C**) Bias (predicted − measured) by labelling time in half-decade bins with at least 200 points: mean (line) and interquartile range (shaded). The model under-predicts uptake at the shortest times and over-predicts it at long times.

**Table 2:** Agreement between predicted and measured uptake.

| Level | n | Pearson r | Spearman ρ | RMSE | Bias |
|---|---|---|---|---|---|
| All measurements pooled | 536,851 | 0.592 | 0.613 | 0.276 | +0.047 |
| Median over datasets | 1,454 | 0.682 | 0.696 | 0.257 | +0.064 |
| Median over studies (each study’s median dataset) | 147 | 0.673 | 0.684 | 0.261 | +0.040 |

Agreement between predicted and experimentally derived HDX-MS data was best in confidently predicted regions (pLDDT ≥ 90: r = 0.58) and poorest where pLDDT was in the range of 50-70 (r = 0.33), the range where AlphaFold models are in general least reliable. Errors were also dependent on labelling time, where the BV model routinely under-predicted uptake at 15s or less (bias −0.078) and over predicted it beyond 20 min (+0.159). This pattern points to a protection factor distribution that is too narrow, rather than to errors in the intrinsic rates.

### HDX-MS identifies gross misfolding but detects register shifts less reliably

To test whether HDX-MS can distinguish a correct structure from a subtly wrong one, we built 10 partially misfolded decoy structures for each AlphaFold model, each altering one contiguous segment with the confidently predicted, experimentally covered region (Figure 4A,B,C,D). Three types of misfolding were explored; unfolded segments (*i.e*. segments which *should* be folded being displayed on AlphaFold as unfolded), misplacement elements (helices and beta strand elements rotated and re-docked elsewhere on the structure) and register shifts, where the segment’s sequence is threaded one to four positions along its own backbone. Decoys that changed no predicted value for a dataset’s peptides were excluded, leaving 2,343 decoys of 237 proteins in 13,188 comparisons with 1,350 datasets (See Table S5 and S7).

**Figure 4.**
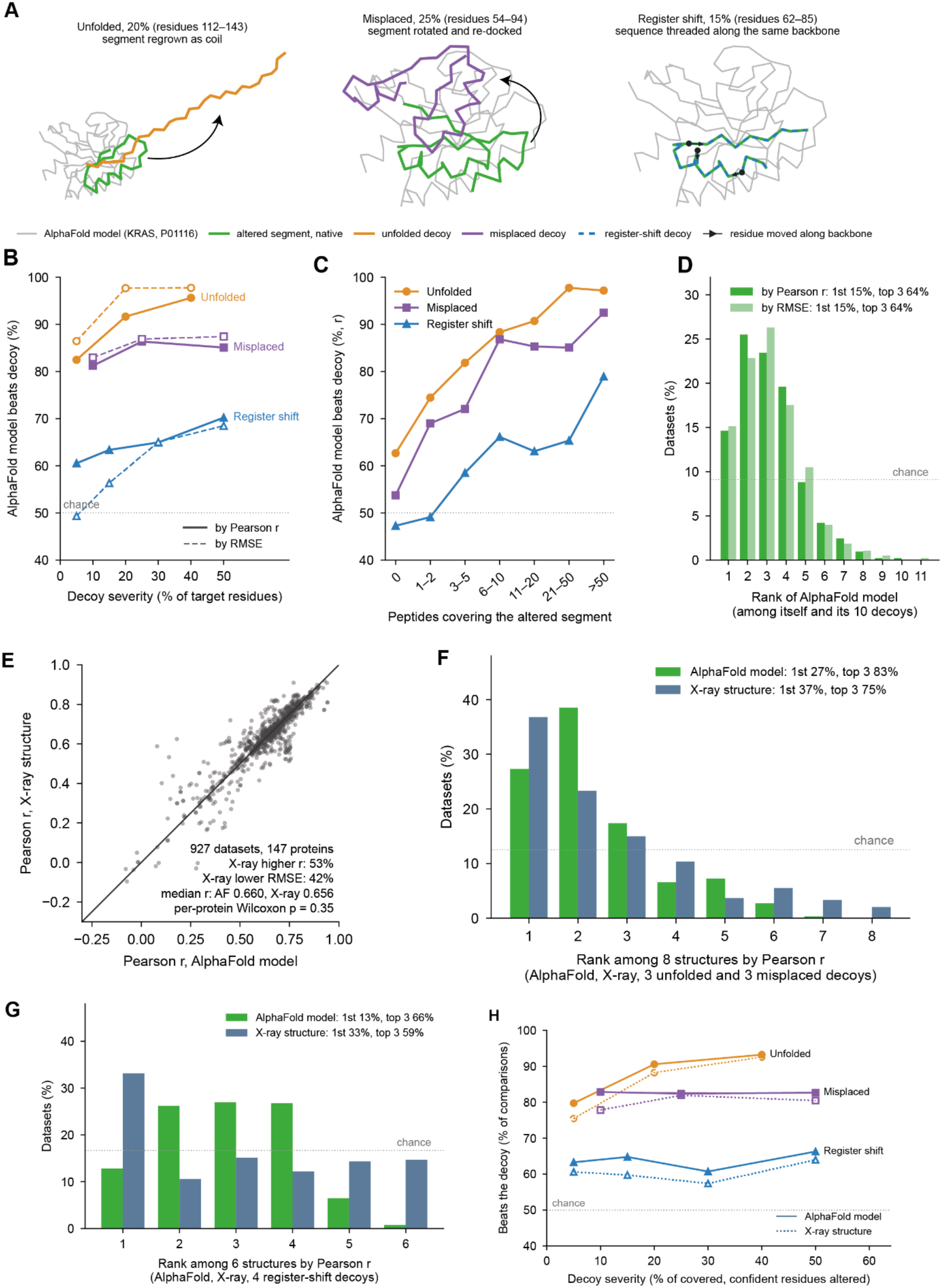
HDX-MS detects gross errors in predicted structures but not register shifts, and AlphaFold models perform as well as X-ray structures. (A) The three decoy types, shown for the AlphaFold model of KRAS (UniProt P01116) as Cα traces projected on the model’s first two principal axes: an unfolded segment regrown as coil, a misplaced segment rotated and re-docked against the protein, and a register shift, in which the sequence is threaded along the same backbone so that each residue moves to its neighbour’s position (small arrows). Green marks the altered segment in the AlphaFold model. (B) Percentage of comparisons in which the AlphaFold model agrees better with the data than a decoy, by decoy type and severity (share of covered, confidently predicted residues altered), judged by Pearson r (solid) or RMSE (dashed). Data are 13,188 comparisons of 2,343 decoys of 237 proteins with 1,350 datasets; decoys that change no prediction for a dataset are excluded and ties count one half. (C) Win rate by r against the number of peptides overlapping the altered segment; bins with fewer than 30 comparisons are not shown. (D) Rank of the AlphaFold model among itself and its 10 decoys, by r and by RMSE (1,353 datasets). (E–H) The 927 datasets on 147 proteins with an X-ray structure covering the measured region, each structure scored on the points covered by every structure compared. (E) Pearson r per dataset for the X-ray structure against the AlphaFold model; the line is y = x. (F) Rank of the AlphaFold model (green) and the X-ray structure (grey-blue) by r among eight structures: these two and the protein’s three unfolded and three misplaced decoys. (G) The same among six structures: the AlphaFold model, the X-ray structure and four register-shift decoys. In F and G, decoys that change no prediction tie with the AlphaFold model and do not outrank it. (H) Percentage of comparisons in which the AlphaFold model (solid) or the X-ray structure (dotted) has higher r than a decoy, by decoy type and severity, excluding decoys that change no prediction. Grey dotted lines mark chance.

The native model gave a higher r that the decoy in 78% of comparisons, but this depended strongly on the type of error (Table 3). Unfolded segments were detected in 90% of comparisons and misplaced elements in 84%, rising with the magnitude of the change.

**Table 3:** How often the native AlphaFold model scores better than a decoy.

| Decoy Type | Severity (% of target residues altered) | Comparisons | Native better by r | Native better by RMSE |
|---|---|---|---|---|
| Unfolded Segment | 5/20/40 | 3957 | 82%/92%/96% | 86%/98%/98% |
| Misplaced Element | 10/25/50 | 3979 | 81%/86%/85% | 83%/87%/87% |
| Register Shift | 5/15/30/50 | 5252 | 61%/63%/65%/70% | 49%/56%/65%/68% |
| All decoys | - | 13188 | 78% | 78% |

Register shifts were detected in 65% of structures. Among 11 structures per dataset, the native model ranked first in 15% of datasets and in the top three in 64%. In 67% of datasets at least one decoy scored better than both the AlphaFold model and the crystal structure, usually one whose altered region was covered by few peptides.

### Experimental structures do not outperform AlphaFold Models

For 927 datasets on 147 proteins we also identified X-ray structures covering the measured region (median resolution 2.13Å) (See Figure 4E-H and Table S6). X-ray structures were used rather than cryo-EM structures as cryo-EM structures frequently have broad distributions of resolution across the protein structure, meaning there is already an inherent variability in confidence across the structure. X-ray gave higher r in 53% of datasets and lower RMSE in 42%; median r 0.656 vs 0.660, p = 0.35 (Figure 4E). One notable exception were disordered proteins (for example dataset PXD083225 on α-synuclein (Trolese *et al*, 2026)) where AlphaFold routinely overfolds these proteins causing large deviations between predicted and observed HDX-MS data.

### Systematic Testing of proposed prediction refinements

We tested four refinements suggested by recent studies or from common practice, each on the same dataset of 536,851 measurements.

### Shared per-peptide loss factors

Following Byju et al.,(Byju *et al*, 2026) we fitted one loss factor per peptide, shared across states and times, to datasets without back-exchange correction. Cross-validated by leaving out one state, pooled r rose from 0.592 to 0.717 and RMSE fell from 0.276 to 0.226. However, 26% of factors reached the lower bound of 0.5 (median 0.64), implying that they absorb forward-model error as well as back-exchange, and decoy discrimination was unchanged (78%).

### Electrostatics

Adding a screened Debye–Hückel term to ln PF, after Streit et al. (Streit *et al*, 2026), reduced the bias from +0.047 to +0.012 and RMSE from 0.276 to 0.269. Correlation changed little (pooled r improved from 0.592 to 0.596; higher in 54% of datasets, median gain 0.002). A uniform shift of ln PF reproduced most of the RMSE gain. The term helped folded proteins, worsened disordered ones, and did not improve register-shift detection (65% accuracy with and without).

### Intrinsic-rate reference

Tri-alanine (Stofella *et al*, 2025) and oligopeptide-corrected reference rates changed pooled r by less than 0.002 and increased the bias. Tri-alanine rates improved agreement slightly at 15 s or less (from r 0.582 to 0.589) and worsened it at *the longest times*.

### First residues of each peptide

Excluding the first two residues rather than one slightly improved agreement measured in deuterons (r 0.750 to 0.756). It slightly worsened agreement in fractional uptake (median dataset r 0.682 to 0.676), because deposited maximum-uptake values assume one lost residue. CaudipteryX therefore excludes one residue by default.

## Discussion

Since the widespread adoption of AlphaFold, HDX-MS has routinely been used to investigate molecular biology questions using predicted structures. In this study we wanted to see, using real world HDX-MS data, whether there existed an analytical structure that could adequately predict HDX-MS data from an AlphaFold structure with sufficient accuracy to allow the confident assignment of AlphaFold structures from HDX-MS data. Essentially, we wanted to ask; how confident can I be when I paint by HDX-MS data onto an AlphaFold structure, that the HDX-MS data I am working with relates to that structure?

From this analysis, we found that a single static structure, scored with a two-parameter empirical model, explains about a third of the variance in deposited HDX-MS data (pooled r 0.59), and more within individual datasets (median r 0.68) and studies (median r 0.67). This analysis needs no simulation, fitting or per-protein adjustment, and AlphaFold models perform as well as crystal structures. For most HDX-MS users this sets a practical expectation: a predicted structure is a reasonable starting point for interpreting uptake, and large disagreements are worth examining as possible dynamics, binding or modelling errors.

The remaining disagreement has identifiable sources. The time-dependent bias, with under-prediction at the earliest times (−0.08) and over-prediction at the latest (+0.16) (Figure 3C), indicates that Best and Vendruscolo protection factors from a static structure span too narrow a range. Amides that are protected in the ground state but open transiently are not distinguished from those that are rarely open, which is what ensemble and open-state models aim to capture (Streit *et al*, 2026). Back-exchange is the second major source. Where per-peptide controls existed, normalising to them improved every dataset, and for α-synuclein the assumed 30% loss nearly erased the correlation highlighting how critical back exchange correction is for disordered and flexible proteins.

The decoy experiments define what HDX-MS can validate. Unfolded and misplaced segments changed predicted uptake enough to be detected in most comparisons (90% and 84%). Register shifts, which preserve secondary structure and burial while moving residues along it, were detected in 65%, and the smallest in 61%. This agrees with ValDX’s finding that agreement with uptake curves is insufficient to identify correct ensembles (Siddiqui *et al*, 2026), and extends it to 237 proteins. In practice, HDX-MS can flag gross errors in a predicted structure but should not be used alone to confirm fine details of a fold. It may be that this is due to the ambiguity of uptake assignment to specific residues at peptide level HDX-MS data; it is conceivable that anchoring a small subset of residues to single-residue level solvent exchange would combat register shifting quite reliably, this will need to be further explored in subsequent studies.

CaudipteryX is complementary to ensemble reweighting. The ensemble methods address cases where one structure is not enough; our benchmark gives them a baseline to beat, and a test set far larger than the systems used so far. Our results also bear on their design choices. Shared per-peptide loss factors (Byju *et al*, 2026) raised cross-validated r from 0.59 to 0.72, but a quarter reached their bound and none improved structure discrimination, so fitted loss factors should be constrained or validated independently. An electrostatic term (Streit *et al*, 2026) mainly corrected the overall bias on peptide-level data. Tri-alanine reference rates (Stofella *et al*, 2025), which help for millisecond exchange in disordered proteins, made no difference at conventional labelling times. However, it may be noted that the research of Stofella *et al* noted that salt was a likely contributor of solvent exchange rate disparity and no correction has been applied for salt concentration throughout this study – it may be necessary to systematically explore how salt impacts solvent exchange rates, especially on very short timepoints.

To conduct that analysis, it was necessary to build a database of real world HDX-MS data. Using publicly available datasets on the PRIDE/ProteomeXchange databases, we were able to extract this data after curation. Through this process, several issues became apparent in how we report HDX-MS data. Firstly, it is often unclear what correction has been applied to the HDX-MS data in peptide tables. For example, if the labelling experiment was conducted in 75% D_2_O, some software may correct, depending on user preference, for that deuterium level by scaling peptides so a peptide measuring 75% deuteration absolute is altered to a 100%. However, it is not clear within the output files whether the values reported are the scaled or not. Secondly, it is often not clear whether maximum deuteration correction has been applied and how, whether this correction was conducted on a peptide-by-peptide basis (using a maximally deuterated protein sample) or a blanket whole dataset correction. Thirdly, several datasets labelled Max Deuteration datasets in uptake samples as arbitrarily long timepoints (e.g. 186,400 s). Discerning whether this was a “real” timepoint or not was problematic. Fourthly, many datasets, including the authors’, make use of alterations in temperature or pH to increase the range of labelling “timepoints”. Typically, a timepoint may be conducted at ~0°C (on ice), with a 10x estimated reduction in labelling time (i.e. a 100 s timepoint on ice would be described at 10 s). However, whether this correction had been applied within the dataset was frequently unclear. Finally, many datasets used a combination of labelling units (e.g. 10s, 30s, 1 min, 10 min, 2 hours) – this also made data extraction problematic. Many of these issues are partially solved by the proposed HXMS data format (Weber *et al*, 2026), but not all.

Two recommendations follow for experimentalists and depositors. First, include a fully deuterated or maximally labelled control and deposit it with the data: only 16% of studies in our set were corrected, yet within-dataset normalisation improved agreement every time. Second, deposit complete metadata (time units (in seconds), pH, temperature (in Celsius), D_2_O fraction and back-exchange treatment) in machine-readable form. Much of our curation effort went into recovering these from supplementary files, material and methods section, and in some cases directly contacting data depositors.

This study has multiple limitations. The benchmark is dominated by folded, soluble proteins and by a few large studies, which is why we report per-study as well as pooled statistics. The 30% back-exchange assumption applies to most datasets and introduces dataset-specific scaling errors that affect RMSE but not r. Complexes were scored against monomer structures unless a complex structure was available, and EX1 kinetics were not modelled.

Overlapping peptides share residues, so measurements are not independent. Finally, each decoy perturbs one segment, whereas real AlphaFold errors can be more distributed.

## Methods

### Forward Model

For the baseline model, the following forward model was used. Structures are read from PDB or mmCIF files; for AlphaFold models the B-factor column gives pLDDT. For each residues with a backbone amide (excluding proline residues and the N-terminus of each polypeptide chain), Nc is the number of heavy atoms within 6.5 Å of the amide nitrogen, excluding residues i-2 to i+2 of the same chain, and Nh is the number of oxygen atoms with 2.4 Å of the amide hydrogen, excluding its own residue. Heavy atoms of all chains and non-water ligands in the file contribute. Distances are found with a k-d tree.

Where the amide hydrogen is absent, as in with AlphaFold models, it is placed 1.01 Å from the amide nitrogen in the peptide plane, on the bisector opposite C(i-1) and Cα(i). Protection factors follow the Best-Vendruscolo relation:

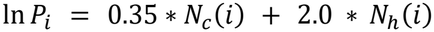

Intrinsic exchange rates (k_int_) were calculated with the Englander group parameters (Bai *et al*, 1993; Connelly *et al*, 1993; Nguyen *et al*, 2018) accounting for pD (pH read + 0.4 x D_2_O Fraction), temperature, neighbouring side chains, termini cis-prolines and disulphides. The poly-DL-alanine reference was the default with oligopeptide-corrected and tri-alanine rates (Stofella *et al*, 2025) tested as alternatives. Observed rates were:

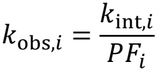

EX2 kinetics were assumed throughout the analysis. Uptake of a peptide at time *t:*

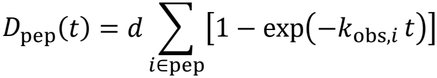

Where *d* is the D_2_O fraction of the labelling buffer and the sum runs over the peptide’s amides, excluding the first residue (unless explicitly stated as the first two residues) and prolines. The predicted fractional uptake in *D*_pep_(*t*)/(*n. d*) where *n* is the number of amides counted.

### Electrostatics Term

Where stated, an electrostatic contribution after Streit at al was added to the Best-Vendruscolo protections factor, using the screened Coulomb (Debye-Hückel) potential φ at the amide hydrogen:

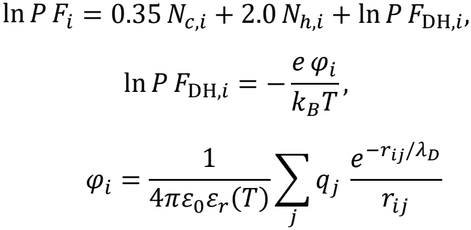

Where *e* is the elementary charge, *k*_*B*_ Boltzmann’s constant, *T* is the labelling temperature (in kelvin), *q*_*j*_ the partial charge of atom j, *r*_*ij*_ its distance from the amide hydrogen of residue *i, ε*_*r*_ (*T*) the relative permittivity of water and *λ*_*D*_ the Debye screening length. Charges were AMBER ff14SB(Maier *et al*, 2015) united-atom partial charges scaled by 0.75, excluding atoms of residues i−1 and i. The relative permittivity of water was a function of temperature, the Debye length was set by an ionic strength of 150 mM, and histidine charges were weighted by protonation at pKa 6.5.

### Benchmark Curation

#### Data source

Benchmark data was obtained searches of PRIDE/ProteomeXchange for HDX-MS datasets conducted in March-June 2026. This was also supplemented by Claude AI (Anthropic), Google, and ChatGPT (Open AI) searches to find any other potential datasets which may have qualifying data. All datasets were then screened for bottom-up HDX-MS (*i*.*e*. peptide level HDX-MS) data. Studies using largely peptides/nanobodies/synthetic protein-like assemblies were excluded. Datasets focusing on protein folding studies (for example, through the titration of denaturants) were excluded. Continuously labelled and in-drop labelling studies were excluded. Studies focusing on cellular HDX-MS protocol development (such as the use of cellular lysates) were excluded. Finally, only manuscripts which had undergone peer review (*i*.*e*. had a PMC record) and thus were a final version of record were included.

#### Parsing

For each dataset, tabular files (.csv, .tsv, .txt, .xlsx, .xls, .xlsm and .xlsb under 300 MB, and .zip or .7z archives under 250 MB) were downloaded; raw instrument files and search-engine outputs were not. A table was read as uptake data if its columns could be matched to peptide start, end, sequence, state, exposure time and uptake (Da, %D or fractional uptake); peptide maps without exposure or uptake were not used. Tables were quarantined if their median relative uptake was below 3% (difference or fraction tables) or above 100%, or if more than 5% of rows fell below −10% or above 130%. Identical tables deposited twice in one dataset were merged, and a dataset sharing at least 80% of its measurements with an earlier one was treated as a re-deposit, keeping only the earlier dataset. Each protein was mapped to UniProt from its peptide sequences, using the deposited FASTA or a UniProt search, with a consistent residue offset. In total, 167 datasets yielded peptide-level uptake data (588,763 peptide rows). The search criteria and the fate of every dataset are given in Tables S3–S4.

#### Curation

Each study was reviewed against its deposit and supplementary files to confirm time units, pH (or pD), temperature, D_2_O fraction, back-exchange correction and the presence of fully deuterated controls. Where supplementary tables were more complete than the deposit, they replaced it. Measured uptake was converted to fractional uptake as uptake / (maxD × D_2_O fraction × 0.7) by default. Datasets corrected for back-exchange used uptake / (maxD × D_2_O fraction), and datasets with per-peptide maximally labelled controls were normalised to them. Datasets were excluded if they had fewer than 5 peptides or 20 points; were saturated (≥ 50% of points ≥ 0.95), flat (SD < 0.08) or implausible (> 20% of points > 1.3); did not change with time (median per-peptide range < 0.05 with mean ≥ 0.6); or were maximally deuterated controls. 3,633 measurements (0.7%) in six studies carry labelling times above two days, some of them likely, but not certainly, placeholder values for controls; excluding them changes pooled r by 0.001.

#### Structures

AlphaFold models were downloaded from the AlphaFold Protein Structure Database (Varadi *et al*, 2021) on 30 November 2026 for each UniProt accession. All are AlphaFold2 monomer predictions (database model version 6 for 243 accessions and version 1 for 3), with pLDDT read from the B-factor column. Proteins without an AlphaFold DB entry were modelled with ESMFold (Lin *et al*, 2023) or scored against experimental structures, as noted in Table S6. Where a complex structure was available in a bound state it was used instead. X-ray structures were selected from the PDBe best-structures list for each accession taking the top three candidates by coverage and resolutions, and renumbered to UniProt by sequence alignment.

### Protein states, complexes and bound states

Each protein state of a study (apo, ligand- or partner-bound, mutant, or other condition) was treated as a separate dataset with its own uptake table, labelling conditions and statistics. Of the 1,454 datasets, 1,429 come from proteins measured in more than one state (284 of 309 study–protein pairs; median 3 states). States that were fully deuterated controls, identified from their names (for example “100% D_2_O”, “max D” or “FD”), were removed, and control time points coded within a deposit were dropped or used for per-peptide normalisation.

Unless stated otherwise, every state of a protein was scored against the same monomeric model, usually the AlphaFold DB model of its UniProt accession, and only the measured chain was scored. Ligands, cofactors, nucleic acids and partner proteins were therefore not modelled, and mutants were scored against the wild-type model, so predictions are identical across the states of a protein measured under the same conditions. For 11 studies (63 datasets) the curation named an experimental or complex structure (Table S1). In these, each copy of the protein in the structure was scored separately with all other chains, nucleic acids and ligands present as contacts, and the predictions were averaged over copies. Thus, binding partners contributed to Nc and Nh only where a complex structure was used.

To test whether bound states affect the results, we repeated the analysis on states classified as unbound from their names and the curation (1,027 datasets in 131 studies scored against monomer models). Agreement was unchanged (pooled r 0.587, median study r 0.673, against 0.592 and 0.673 for all states), and bound states were predicted as well as unbound states of the same protein (147 study–protein pairs; median r 0.649 vs 0.651; Wilcoxon p = 0.70). The benchmark therefore measures how well a single unbound structure predicts uptake in each state, not how well CaudipteryX captures the changes caused by binding.

#### Decoys

For each AlphaFold model, ten decoys were generated, each perturbing one contiguous segment chosen among residues with pLDDT ≥ 70 that are covered by peptides. Register shifts threaded the segment’s residues one to four positions along its own backbone. Unfolded segments were regrown as polyproline-II or β-region coil, choosing the least-clashing of 200 random coils. Misplaced segments, with boundaries snapped to loops, were rotated and re-docked against the protein, choosing the best of 150 poses without heavy-atom clashes. Side chains were transplanted from the native rotamers in each residue’s backbone frame. Decoys kept native numbering and pLDDT values so that neither revealed them. Win rates use only decoys that change at least one predicted value for the dataset (13,188 of 13,530 decoy–dataset pairs); the rank of the native model is among all 11 structures. Decoys were generated through a custom python script (make_decoys.py). For each decoy description see Table S5, and overall decoy win rates see Table S7.

##### Register shift

The backbone residues’ spatial positions remain in place, but each residue’s sequence is moved one to four positions along it, cyclically within the segment (i.e. structures such as a helix or strand stays in place, but the wrong residues occupy it). a

##### Unfolded segment

The backbone is regrown from the preceding residue by building N, Cα and C from ideal bond lengths and angles. Backbone angles are drawn from the polyproline-II region (φ ≈ −75°, ψ ≈ 145°) 60% of the time, otherwise from the β region (φ ≈ −120°, ψ ≈ 130°), with SD 15°. Of 200 random coils, the one with the fewest heavy-atom clashes (under 3.5 Å) against the rest of the protein is kept.

##### Misplaced element

The segment is treated as a rigid body, with its ends moved to the nearest loops. Firstly, it is rotated 120–180° about a random axis and pushed in towards the protein from a random direction. Then a bisection search finds the closest approach where no more than 1% of its atoms clash (under 2.8 Å). Finally, the best of 150 such poses, scored by contacts within 4.5 Å, is kept.

### Scoring and Statistics

#### Matching and Scale

Each measured peptide is matched to the structure by residue numbers or sequence, and its predicted uptake is calculated at the exact measured labelling time. Measured and predicted uptake are both expressed as fractional uptake, uptake divided by the number of counted amides. The assumed recovery (0.7 by default, 1.0 for corrected data) is identical for every structure scored against a dataset.

#### Per-dataset statistics

For each dataset and structure, CaudipteryX computes over all matched points:

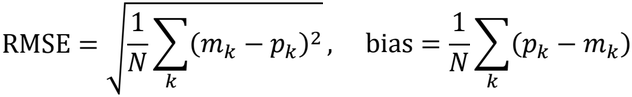

Where *m* and *p* are measured and predicted fractional uptake. It also reports Pearson r and Spearman ρ between *m* and *p*, the mean absolute error in daltons and, when replicate standard deviations are supplied for every point, a reduced χ^2^:

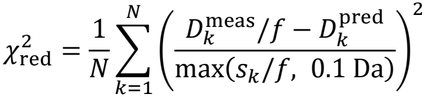

where 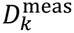 and 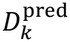 are the measured and predicted deuterium uptake of point k in daltons, *s*_*k*_ is the replicate standard deviation of the measurement in daltons, and f is the assumed deuterium recovery (0.7 by default, 1.0 for corrected data). The 0.1 Da floor stops points with very small replicate SDs from dominating. No parameters are fitted, so the sum is divided by N rather than by N minus the number of parameters; a value near 1 means the disagreement is comparable to the experimental noise.

### Benchmark Statistics

#### Ranking structures

Structures scored against one dataset are ranked by RMSE, with the difference from the best reported. Ranking uncertainty is estimated from 1,000 bootstrap resamples of peptides, recomputing each structure’s RMSE from per-peptide sums of squared errors. Peptides rather than points are resampled because the time points of one peptide share residues and errors.

#### Overlapping peptides

Predictions are computed per residue and summed over each peptide, so overlapping peptides receive consistent predictions for the residues they share; no residue-level deconvolution of the measurements is attempted. Each peptide is scored as an independent point, however, so overlapping peptides count shared residues more than once: 93% of peptides overlap at least one other in the same dataset, and the median dataset measures each covered amide 2.8 times (interquartile range 2.1–3.8) (this is akin to the “redundancy” score in most HDX-MS datasets). To check that this redundancy does not drive the results, we recomputed the main statistics in two ways, using the same predictions (Table S8). First, a non-redundant subset kept, in each dataset, peptides chosen shortest-first so that no two share an exchangeable amide, and one row per peptide and time (45,906 peptides, 179,636 points). Second, every point was weighted by the inverse of the mean number of peptides covering its amides, with repeated rows of one peptide and time sharing a single weight, so that each residue contributes equally. Agreement was essentially unchanged (non-redundant: pooled r 0.598, Spearman 0.624, RMSE 0.293, median dataset r 0.686, median study r 0.674; coverage-weighted: 0.598, 0.619, 0.283, 0.680 and 0.661; all peptides: 0.592, 0.613, 0.276, 0.682 and 0.673).

#### Pooled Statistics

Pooled statistics combine all points. Because points within a dataset are correlated and large studies contribute many datasets, we did not derive p-values from pooled correlations. Per-dataset values were summarised by their median, per-study values as the median over studies of each study’s median dataset, and groups were compared with one value per study (Mann–Whitney U). Paired comparisons on the same datasets or proteins used Wilcoxon signed-rank tests. A decoy or crystal structure “wins” a dataset when its r exceeds the native model’s; win rates by RMSE are also reported. Shared per-peptide loss factors (after Byju et al.) were fitted for datasets without back-exchange correction, one per peptide j of a study and protein, shared across its states and labelling times:

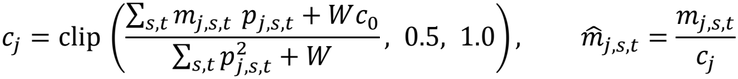

where *m*_*j,s,t*_ is the measured fraction of maximal uptake of peptide j in state s at time t before any back-exchange correction, *p*_*j,s,t*_ the predicted fraction, *c*_0_ = 0.7 the global recovery used elsewhere, and W = 1 the weight of a weak pull towards *c*_0_. Without the clip and the pull, *c*_*j*_is the least-squares scale that best maps predicted onto measured uptake for that peptide; the corrected measurement is 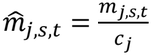. To avoid fitting *c*_*j*_ to the points it corrects, it was evaluated out of sample: for each state, the sums run over the peptide’s other states only (leave one state out), or for each time point over its other time points only (leave one time out). A peptide measured in no other state or time keeps *c*_0_.

#### Reproducibility

The benchmark is frozen as version 1: one snapshot of the curation sheet, one list of 1,454 datasets and CaudipteryX 1.8.8. The baseline and every model variant were run on the same inputs and compared on the same 536,851 points, and a single script regenerates Tables 1–4 from these runs.

**Table 4:** Effect of model refinements.

| Model | Pooled r | Spearman | RMSE | Bias | Median dataset r | Median Study r |
|---|---|---|---|---|---|---|
| Best–Vendruscolo, 30% back exchange (baseline) | 0.592 | 0.613 | 0.276 | +0.047 | 0.682 | 0.673 |
| + shared loss factors (leave one state out) | 0.717 | 0.716 | 0.226 | +0.029 | 0.783 | 0.781 |
| + shared loss factors (leave one time out) | 0.707 | 0.707 | 0.230 | +0.032 | 0.768 | 0.763 |
| + Debye–Hückel electrostatics | 0.596 | 0.620 | 0.269 | +0.012 | 0.686 | 0.675 |
| Tri-alanine reference rates | 0.590 | 0.610 | 0.284 | +0.077 | 0.680 | 0.672 |
| Oligopeptide reference rates | 0.591 | 0.611 | 0.281 | +0.069 | 0.681 | 0.672 |
| First two residues excluded | 0.589 | 0.614 | 0.293 | +0.004 | 0.676 | 0.671 |

## Software and data availability

CaudipteryX v1.8.8 is available at https://github.com/Glenn-Masson/caudipteryx under a MIT licence, as Python source and a Windows executable. The frozen benchmark, decoys, scripts and per-dataset results are available at ***[Zenodo DOI]***

## Generative AI Statement

CaudipteryX 0.1 was written by Dr Glenn Masson in Python 3.13. Addition of GUI and multiple rounds of bug checking/fixes were completed by Claude Code AI (Anthropic). Code was then double checked by the authors for bugs. An initial search for HDX-MS data used the Nature Portfolio citation tracker (Dimensions.AI), followed by further searches by the authors on PRIDE/ProteomeXchange, and Claued AI (Anthropic) and ChatGPT. Duplication of studies was checked using Claude AI (Anthropic). Manuscript was checked for errors and typos by Claude AI (Anthropic).

## Statistics and Graphing

Statistical analysis outside of CaudipteryX was conducted using GraphPad Prism version 11.2.0, with the Wilcoxon, Mann–Whitney, Spearman and bootstrap statistics were computed in Python (SciPy, pandas).

## Acknowledgements

HDX-MS equipment was funded by BBSRC Capital Equipment Fund BB/V019635/1. GRM is funded by a Baxter Fellowship from the University of Dundee. We thank Professor Geoffrey Barton, Dr James Abbott, Marek Gierlinski for critical reading of the manuscript, helpful suggestions and insights.

## Contributions

**Rupam Bhattacharjee**: Conceptualisation; Resources; Data curation; Formal analysis Investigation; Validation; Methodology; Writing—original draft; Writing—review and editing. **Glenn R Masson**: Conceptualisation; Resources; Data curation; Formal analysis; Supervision; Funding acquisition; Validation; Investigation; Visualisation; Methodology; Writing—original draft; Project administration; Writing—review and editing.

## References

Abramson J, Adler J, Dunger J, Evans R, Green T, Pritzel A, Ronneberger O, Willmore L, Ballard AJ, Bambrick J, et al (2024) Accurate structure prediction of biomolecular interactions with AlphaFold 3. Nature: 1–3

Bai Y, Milne JS, Mayne L & Englander SW (1993) Primary structure effects on peptide group hydrogen exchange. Proteins: Structure, Function, and Bioinformatics 17: 75–86

Best RB & Vendruscolo M (2006) Structural Interpretation of Hydrogen Exchange Protection Factors in Proteins: Characterization of the Native State Fluctuations of CI2. Structure 14: 97–106

Bradshaw RT, Marinelli F, Faraldo-Gómez JD & Forrest LR (2020) Interpretation of HDX Data by Maximum-Entropy Reweighting of Simulated Structural Ensembles. Biophys J

Byju S, Lowe V, Deredge DJ & Marinelli F (2026) Multi-Ensemble Reweighting Enables Structural Interpretation of Differential HDX-MS. bioRxiv: 2026.10.28.762400

Connelly GP, Bai Y, Jeng M & Englander SW (1993) Isotope effects in peptide group hydrogen exchange. Proteins: Struct, Funct, Bioinform 17: 87–92

Deutsch EW, Bandeira N, Perez-Riverol Y, Sharma V, Carver JJ, Mendoza L, Kundu DJ, Wang S, Bandla C, Kamatchinathan S, et al (2022) The ProteomeXchange consortium at 10 years: 2023 update. Nucleic Acids Res 51: D1539–D1548

Hvidt A & Nielsen SO (1966) Hydrogen Exchange in Proteins. In pp 287–386. Elsevier

Jia R, Bradshaw RT, Calvaresi V & Politis A (2023) Integrating Hydrogen Deuterium Exchange–Mass Spectrometry with Molecular Simulations Enables Quantification of the Conformational Populations of the Sugar Transporter XylE. J Am Chem Soc 145: 7768–7779

Jumper J, Evans R, Pritzel A, Green T, Figurnov M, Ronneberger O, Tunyasuvunakool K, Bates R, Žídek A, Potapenko A, et al (2021) Highly accurate protein structure prediction with AlphaFold. Nature 596: 583–589

Kihn KC, Purdy O, Lowe V, Slachtova L, Smith AK, Shapiro P & Deredge DJ (2024) Integration of Hydrogen–Deuterium Exchange Mass Spectrometry with Molecular Dynamics Simulations and Ensemble Reweighting Enables High Resolution Protein– Ligand Modeling. J Am Soc Mass Spectrom 35: 2714–2728

Lee PS, Bradshaw RT, Marinelli F, Kihn K, Smith A, Wintrode PL, Deredge DJ, Faraldo-Gómez JD & Forrest LR (2021) Interpreting Hydrogen-Deuterium Exchange Experiments with Molecular Simulations: Tutorials and Applications of the HDXer Ensemble Reweighting Software [Article v1.0]. Living J Comput Mol Sci 3: 1521

Lin Z, Akin H, Rao R, Hie B, Zhu Z, Lu W, Smetanin N, Verkuil R, Kabeli O, Shmueli Y, et al (2023) Evolutionary-scale prediction of atomic-level protein structure with a language model. Science 379: 1123–1130

Maier JA, Martinez C, Kasavajhala K, Wickstrom L, Hauser KE & Simmerling C (2015) ff14SB: Improving the Accuracy of Protein Side Chain and Backbone Parameters from ff99SB. J Chem Theory Comput 11: 3696–3713

Martens C, Shekhar M, Lau AM, Tajkhorshid E & Politis A (2019) Integrating hydrogen-deuterium exchange mass spectrometry with molecular dynamics simulations to probe lipid-modulated conformational changes in membrane proteins. Nature protocols 14: 3183–3204

Masson GR, Burke JE, Ahn NG, Anand GS, Borchers C, Brier S, Bou-Assaf GM, Engen JR, Englander SW, Faber J, et al (2019) Recommendations for performing, interpreting and reporting hydrogen deuterium exchange mass spectrometry (HDX-MS) experiments. Nature methods 16: 595–602

Nguyen D, Mayne L, Phillips MC & Englander SW (2018) Reference Parameters for Protein Hydrogen Exchange Rates. Journal of the American Society for Mass Spectrometry 29: 1936–1939

Perez-Riverol Y, Bandla C, Kundu DJ, Kamatchinathan S, Bai J, Hewapathirana S, John NS, Prakash A, Walzer M, Wang S, et al (2024) The PRIDE database at 20 years: 2025 update. Nucleic Acids Res 53: D543–D553

Siddiqui AIH, Skyner R, Musgaard M, Krishnamurthy S, Deane CM & Crook OM (2026) A framework for testing structural hypotheses of protein dynamics against experimental HDX-MS data. bioRxiv: 2026.03.02.709114

Stofella M, Seetaloo N, John ANS, Paci E, Phillips JJ & Sobott F (2025) Recalibrating Protection Factors Using Millisecond Hydrogen/Deuterium Exchange Mass Spectrometry. Anal Chem 97: 2648–2657

Streit JO, Peterle D, Tesei G, Invernizzi M, Bottaro S, Schulze TK, Kunz P, Tamiola K & Lindorff-Larsen K (2026) Integrating hydrogen-exchange experiments with conformational ensembles.

Trolese P, Fongaro B, Benetollo A, Scapin V, Scano M, Rampazzo E, Sosic A, Sandonà D, Acquasaliente L & Laureto PP de (2026) Thrombin reshapes α-synuclein biochemical properties by N-terminal truncation. Nat Commun 17: 12025

Varadi M, Anyango S, Deshpande M, Nair S, Natassia C, Yordanova G, Yuan D, Stroe O, Wood G, Laydon A, et al (2021) AlphaFold Protein Structure Database: massively expanding the structural coverage of protein-sequence space with high-accuracy models. Nucleic Acids Res 50: D439–D444

Vendruscolo M, Paci E, Dobson CM & Karplus M (2003) Rare Fluctuations of Native Proteins Sampled by Equilibrium Hydrogen Exchange. J Am Chem Soc 125: 15686–15687

Vinciauskaite V & Masson GR (2023) Fundamentals of HDX-MS. Essays Biochem 67: 301–314

Walters BT, Patapoff AW, Kiefer JR, Wu P & Wang W (2025) Integrating Hydrogen Exchange with Molecular Dynamics for Improved Ligand Binding Predictions. J Chem Inf Model 65: 6144–6154

Weber KC, Lu C, Alvarez RV, Pascal BD & Glasgow A (2026) HXMS: a standardized file format for HX-MS data. Bioinformatics 42: btag113

